# Design of site coupling in a synthetic multi-protein complex through allosteric priming

**DOI:** 10.64898/2026.12.16.774490

**Authors:** Serj Koshian, Larissa D. Baan, Michael Uckelmann, Danny D. Sahtoe

## Abstract

Protein function is often regulated allosterically through effector molecules, giving rise to the complex non-linear behaviour observed in living systems. Designed proteins, however, typically perform a single function and lack the intricate regulation seen in natural systems. The ability to design such regulation would be useful for many biotechnological and biomedical applications. Here we build an allosterically regulated three-component protein–protein interaction system using allosteric priming, an approach in which mutations outside the binding site shift the conformational ensemble towards binding-incompetent states, a shift that a designed effector reverses. In this system, an allosteric communication module (ACM) contains two non-overlapping binding sites that are coupled through engagement with two designed ligands. Binding of ligand 1 to the ACM allosterically promotes engagement of ligand 2. Ligand 2, once bound, allosterically stabilizes the ternary complex by decreasing the rate of dissociation of ligand 1 from the ACM. This framework should enable the design of more complex protein systems.

## Introduction

A defining feature of living systems is regulation of protein function. Proteins rarely act in isolation but operate within multi-protein complexes and signaling networks that often rely on regulatory factors for function^1^. Allosteric binding is a common mode of regulation: occupancy of a ligand at one site of a protein alters the affinity or activity at a second, non-overlapping site^2^. This allows proteins to integrate and process multiple inputs enabling rapid and reversible signaling without the need for new protein synthesis. Because the sites are spatially distinct, allosteric regulatory effects must be transmitted through the protein itself rather than by direct contact or steric hindrance between the ligands.

In hemoglobin, this transmission occurs through a concerted transition between structurally well-defined low and high affinity states^3,4^. Allosteric coupling does not necessarily require well-defined conformational changes. Well-studied examples of this type are the PSD-95 PDZ3 domain and the catabolite activator protein (CAP). In both cases, allosteric sites are coupled through internal dynamics of the molecules such as side chain motions, rather than discrete conformational changes that change the fold^5,6^.

Such behaviour is described by population-shift and ensemble-based models of allostery, in which a protein is represented as a distribution of conformations rather than a single structure. Each ligand binds only a subset of these conformations, and binding redistributes the ensemble towards that subset^7–9^. Coupling between sites depends on the overlap between their ligands’ conformational preferences. If both ligands select the same conformations, each raises the population the other binds and the coupling is positive, whereas if they select different conformations the coupling is negative. Because the ensemble is encoded in the sequence, it can be deliberately perturbed: mutations that alter the conformational landscape change the populations available to each ligand, and therefore the coupling between sites. For instance, CAP mutants that differentially populate the active and inactive states of the DNA-binding domain differ markedly in DNA affinity despite essentially identical interfaces^10^.

As opposed to for instance binder design, for which routine pipelines have been developed^11–13^, allosteric regulation has proved harder to design and no general strategy has emerged. Reliable design of allostery would provide the sharpest test for our understanding of the mechanisms and provide a route to designing more complex protein systems, including protein-based therapeutics. The design strategies reported so far either model an alternative conformation explicitly or create coupling by fusing a second domain. Designed hinges interconvert between two conformations differing by a large, deliberately designed motion, and have been used to design switchable assemblies in response to ligands^14,15^.

Enzymes have been placed under ligand control by inserting a binding domain and tuning the fusion junction so that the enzyme samples less active conformations until ligand binding shifts the ensemble back^16,17^. *De novo* serine hydrolases have been regulated by generating an inactive conformation with subtly distorted active-site geometry through partial diffusion followed by designing effectors that selectively stabilize either the active or the inactive conformation^18^. In each case the design requires either a model of the alternative conformation or genetic insertion/fusion of a second domain.

Here we show that allosteric regulation can be introduced into a single *de novo* designed peptide-binding domain without the aforementioned requirements, but through mutagenesis-mediated allosteric priming: substitutions away from the peptide binding site prime the domain for regulation, lowering peptide affinity through increased sampling of binding-incompetent conformations. Another ligand designed to engage a second non-overlapping site restores binding affinity to the original levels. The result is a three-component complex built entirely from designed parts, in which two protein ligands are allosterically coupled through a single domain. Only the peptide-bound state is modeled while the binding incompetent states arise implicitly from mutations that do not affect the peptide interface. Allosteric coupling therefore originates from the conformational ensemble rather than from designed structural elements, suggesting that the capacity for allosteric regulation is latent in designed proteins and that priming is enough to expose it.

## Results

### Design approach

We aimed to design an allosterically regulated three-component protein–protein interaction system in which one central component presents two distinct, non-overlapping binding surfaces. In this scheme, sites 1 and 2 are coupled: occupancy of either site by a ligand alters the affinity of the other. We sought to achieve this through redistribution of an existing conformational equilibrium rather than through an explicitly designed conformational change, such that neither ligand induces a large structural rearrangement in the central module.

A *de novo* designed ligand binder can serve as the central allosteric communication module (ACM) with its ligand-binding pocket as site 1 (Figure 1). From the general observation that designed proteins are often well-packed and hyperstable, we reasoned that in order to design allosteric regulation into a designed ligand binder, the conformational landscape of the scaffold needs to be altered such that the binding competent conformation is sampled less frequently. To accomplish this effect, we hypothesized that mutations need to be introduced in the binder away from the residues forming the site 1 ligand binding pocket such that the mutants have a lower affinity for the ligand and become primed for regulation (Figure 1). We reasoned that a second ligand designed at a distal non-overlapping site 2 could allosterically remodel the conformational landscape back to the binding-competent distribution and restore the site 1 affinity for the first ligand.

**Figure 1:**
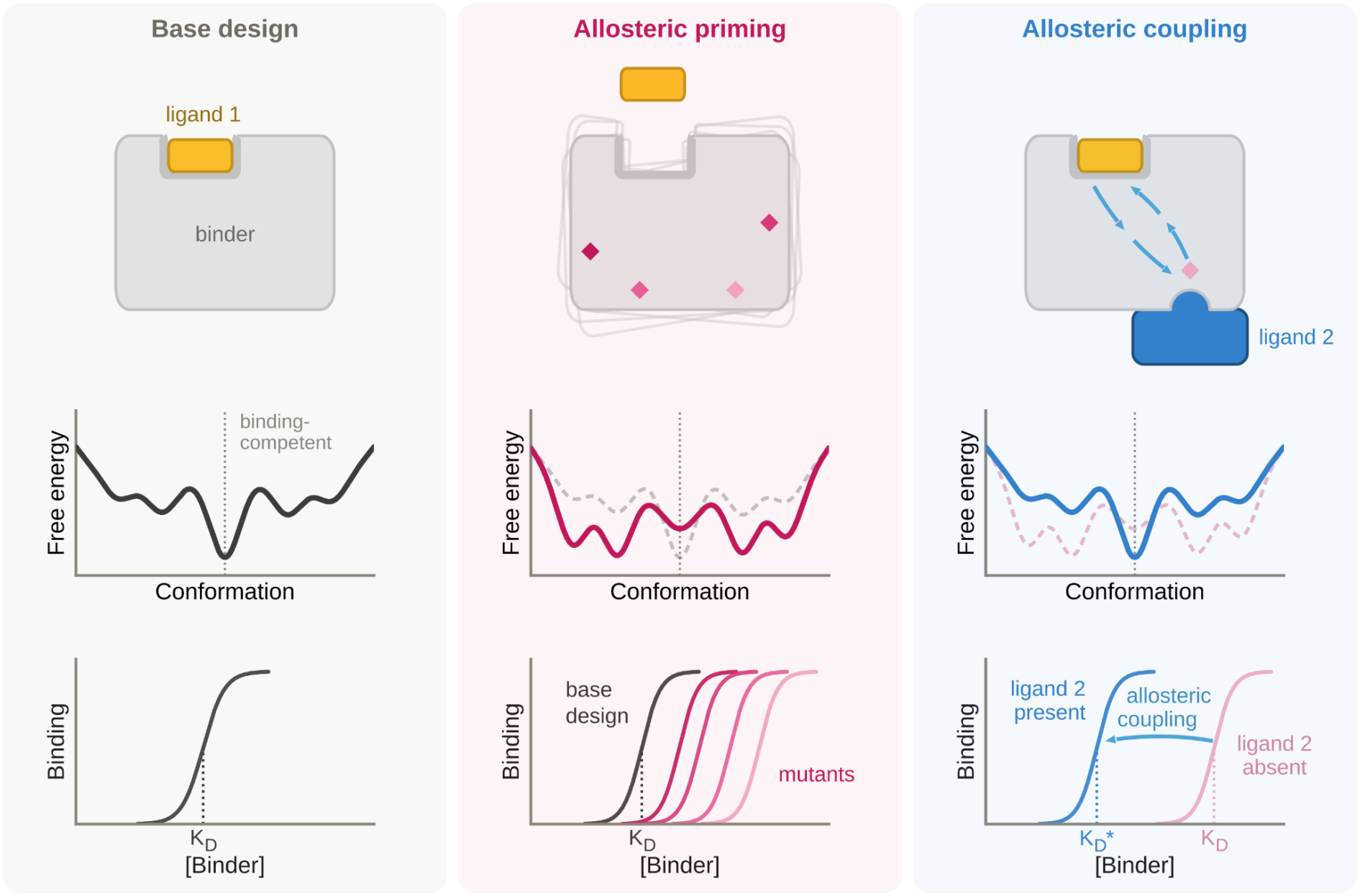
Design concept. A ligand binder (grey) mostly populates a binding competent conformation. Mutations (purple squares) away from its ligand-binding interface redistribute the conformational landscape towards more binding-incompetent states thereby decreasing the affinity for ligand 1 (yellow) but priming the binder for allosteric regulation. A second ligand (blue) designed to bind a non-overlapping second site allosterically promotes ligand 1 binding.

### Designing an allosteric communication module

We started from a structurally and experimentally characterized *de novo* designed peptide-binder pair C104^19^ (Figure 2A). In this design, a short 10-mer peptide ligand, named L1 throughout the manuscript, binds scaffold C104 through β-sheet complementation with an equilibrium dissociation constant (*K*_*D*_) of 157 nM. In our intended three-component system, the C104 binder functions as the ACM with the L1 binding cleft as the first functional site. To alter the conformational landscape and reduce affinity to L1, we introduced mutations in helices α1, α2, α3, and α4 away from the L1 binding residues (Figure 2B). We chose to substitute residues that stabilize adjacent secondary structure elements with alanines or glycines such that the scaffold becomes underpacked. We hypothesized that the binder would therefore sample binding-incompetent states more frequently, priming it for allosteric regulation.

**Figure 2:**
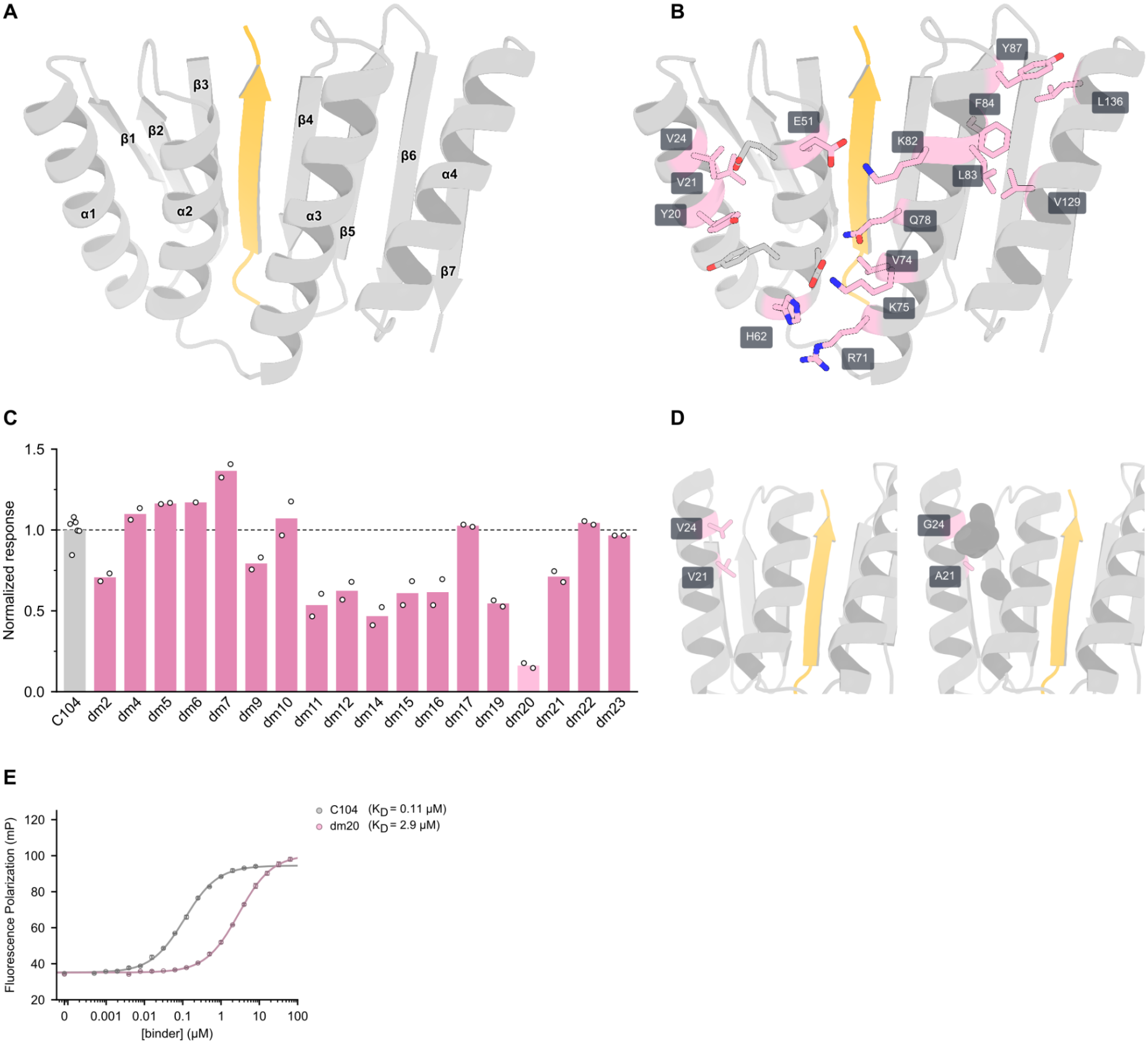
Design of an allosteric communication module. **A)** Model of C104 (gray) bound to L1 (yellow). **B)** Overview of mutants (pink). **C)** Normalized biolayer interferometry responses. Bars represent the mean across biological replicates (n=2 for mutants, n=6 for C104). **D)** The V21A and V24G mutations in dm20. Black spheres represent cavities in the structure. **E)** Titrations of C104 and dm20 against FITC-labeled L1 on FP. Mean ± SD of 3 technical replicates.

We expressed 19 different mutants (Figure 2B and Supplementary Table 1 and supplementary spreadsheet) in *E. coli* and purified them using immobilized metal affinity chromatography (IMAC) followed by size exclusion chromatography (SEC). All mutants except for one eluted as monodisperse peaks in SEC that were indistinguishable from parent design C104 suggesting that they do not aggregate (Supplementary Figure 1). We next measured binding of each mutant to L1 in biolayer interferometry assays by immobilizing biotinylated L1 peptide on streptavidin-coated biosensor followed by incubation with 1 µM of mutant. L1 binding profiles across the mutant panel varied, from profiles virtually identical to C104 to ones showing substantially weaker binding with dm20 being the weakest binder (Figure 2C and Supplementary Figure 2). This variant consists of 2 mutations located in close proximity to each other on helix α1. Semi-buried Val24 was substituted for a glycine while the fully buried Val21 was mutated to an alanine. Combined the mutants create an underpacked crevice at the interface of helices α1 and α2 (Figure 2D). To determine the *K*_*D*_ between L1 and dm20, we employed a fluorescence polarization (FP) assay where we titrated dm20 to fluorescently labeled L1. We measured a *K*_*D*_ of 2.9 µM, ∼26-fold weaker than the original C104 affinity for L1 (Figure 2E and Supplementary Table 2). This was confirmed in biolayer interferometry titration experiments (Supplementary Figure 3 and Supplementary Table 3). Because this mutant was most severely affected, we reasoned that it samples binding incompetent conformations more frequently than the parent design C104 and the other mutants, and therefore has the greatest potential to function as an ACM.

**Figure 3:**
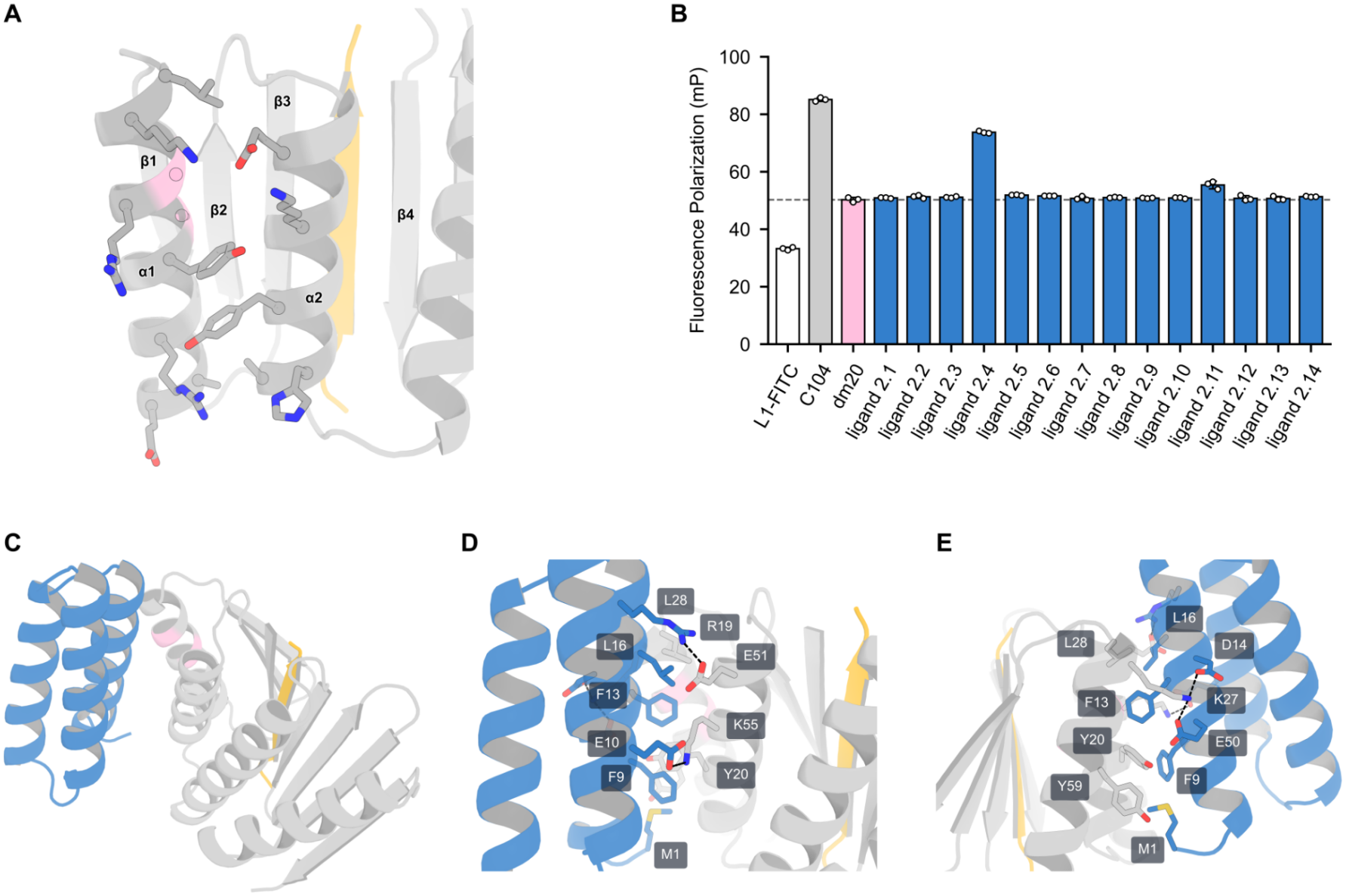
L2 design and screen. **A)** Target site on dm20 AF2 model. **B)** FP screen of designed ligands. Ligand wells contain 5 µM ligand, 1 µM dm20, and 10 nM L1-FITC. dm20 and C104 wells contain 1 µM of each protein and 10 nM L1-FITC. Bars represent the mean of 3 technical replicates. **C-E)** L2 interface with the AF2 model of dm20 (L2 in blue, dm20 in gray, L1 in yellow).

### Design of a site 2 ligand

Having identified locations within the scaffold away from the L1 site that affect binding, we searched for a suitable surface to design a site 2 ligand against. We hypothesized that proximity to these positions was the primary criterion: because these residues are demonstrably energetically connected to the L1 binding cleft, another ligand engaging a surface in their vicinity may be able to affect the first site. We identified the surface patch centered around the dm20 V24G mutation as amenable for this. This patch is slightly more hydrophobic than other sites around and hence presents a targetable pocket (Figure 3A).

We used RFdiffusion and non-gradient descent AlphaFold2 protein hallucination (AF2hall) with custom losses (see methods) to design helical bundle backbones against the L1-dm20 design model with the newly identified site as a hotspot^20–24^ (Supplementary Table 4). After generating backbones, we used ProteinMPNN^25^ to design sequences followed by *in silico* refolding using AlphaFold2 (AF2)^24^. After refolding and filtering (see methods), we selected 15 designs for experimental characterization of which 14 could be purified successfully. To identify designs that affect dm20 binding to L1, we measured binding of dm20 to labeled L1 in presence of ligand 2 designs using FP assays. Designed ligand 2.4, or in short L2, was the only design that clearly affected L1 polarization (Figure 3B). L2 did not interact with L1 (Supplementary Figure 4), and the L1-dm20-L2 complex adopted the expected oligomeric state (1:1:1) in a size-exclusion chromatography coupled to multi-angle light scattering (SEC-MALS) experiment (Supplementary Figure 5). Together these results indicate that L2 engages the intended second binding site, and we therefore selected it for further characterization.

**Figure 4:**
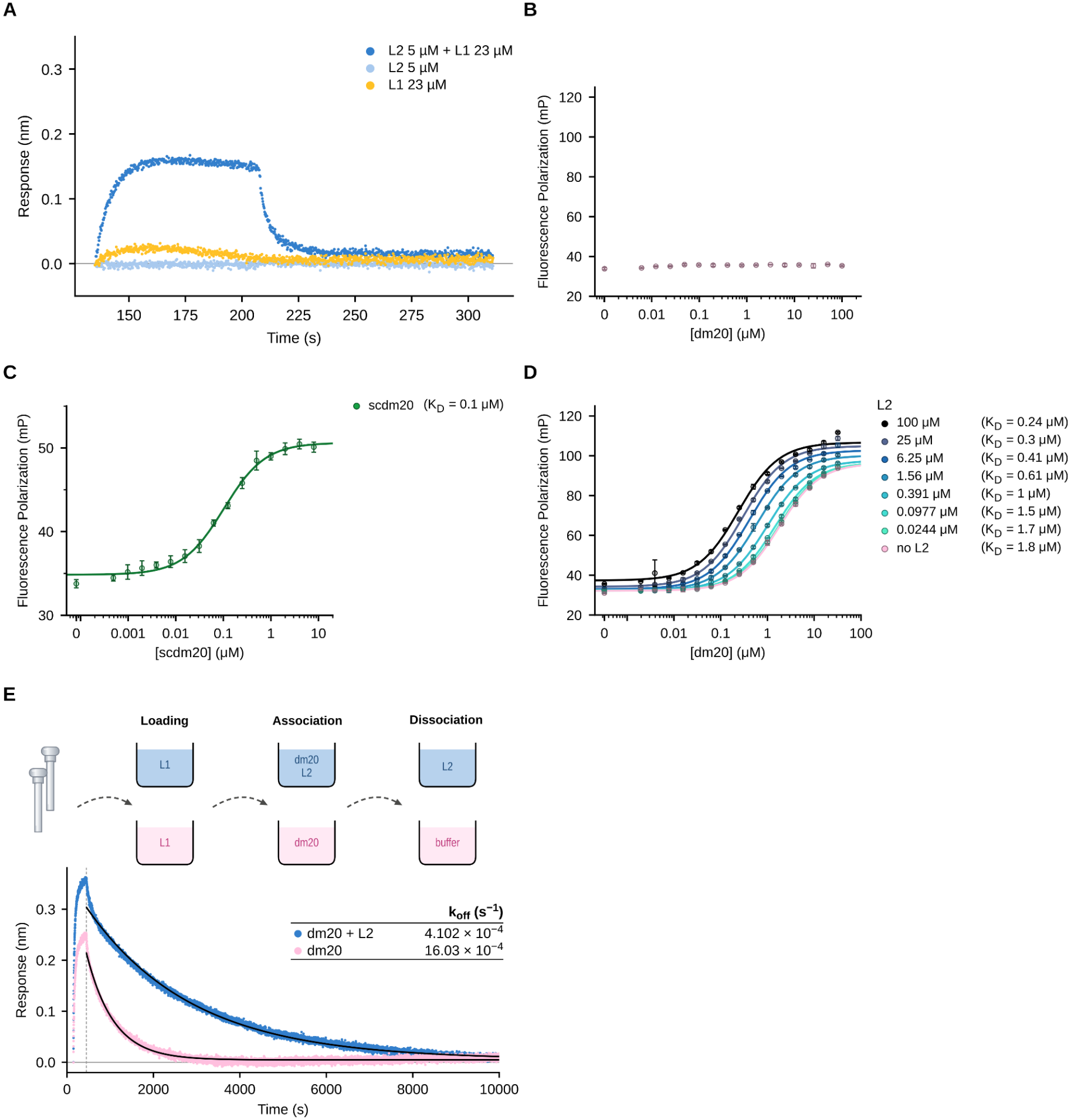
Characterization of allosteric coupling. **A)** BLI with immobilized dm20. **B)** Titration of dm20 against L2-AlexaFluor488 on FP. Mean ± SD of 3 technical replicates. **C)** Titration of scdm20 against AlexaFluor488-labeled L2. Mean ± SD of 3 technical replicates. **D)** Titration of dm20 against L1-FITC with different L2 concentrations. Mean ± SD of 3 technical replicates. **E)** BLI assay for L1-dm20 dissociation in presence and absence of L2. Association to immobilized L1 was performed in 20 µM dm20 with 25 µM L2 (biosensor 1, blue) or 20 µM dm20 alone (biosensor 2, pink), followed by dissociation in 25 µM L2 or buffer, respectively.

L2 is designed as a 64 amino acid three helix bundle whose N-terminal helix docks in between helices α1 and α2 on dm20 (Figure 3C). The primary interface of the designed interaction with dm20 consists of Phe9 and Phe13 packing against hydrophobic elements on dm20 (Figure 3D-E). Most notably the aromatic ring of Phe13 makes a direct packing interaction with V24G, one of the two residues mutated in dm20 compared to C104. In line with this, L2 did not interact with C104 (Supplementary Figure 6). The dm20-L2 interface is augmented with electrostatic interactions centered around residues Lys27, Glu51, and Lys55 in dm20. Consistent with the designed model, an interface mutant (F9K/F13K) on L2 abolished the effect observed in Figure 3B (Supplementary Figure 7).

While L2’s SEC profile was monodispersed, the retention volume suggested it self-associated into a homo-oligomer (Supplementary Figure 8A). We confirmed this in an FP assay where unlabeled L2 was titrated into labeled L2 yielding a midpoint concentration of 5.4 µM (Supplementary Figure 9). A SEC-MALS experiment indicated L2 forms a homo-dimer (Supplementary figure 8B). The residues at the interface of the L2 homo-dimer are likely also employed in the dm20-L2 interface, because the interface mutant in addition to disrupting dm20 binding also substantially decreased self-association (Supplementary Figure 10).

### Characterization of allosteric coupling

To understand if there was coupling between the L1 and L2 binding sites of the dm20 ACM, we performed a series of binding assays. We started with a BLI assay where biotinylated dm20 was immobilized on the biosensor and incubated with L2 and observed no binding (Figure 4A). To assess if the L1 binding site couples to the L2 binding site, we repeated the BLI experiment in presence of 23 µM free L1, a concentration at which L1 nearly fully occupies site 1. Under these conditions, dm20 clearly interacted with L2 suggesting that two sites are indeed coupled as intended. These results were confirmed in two FP experiments. In the first, we titrated dm20 to labeled L2 and again observed no binding (Figure 4B). In the second FP experiment, we instead titrated scdm20 to labeled L2. In the scdm20 construct, L1 is connected to dm20 through a GlyGly linker to form a single chain protein to mimic a constitutive L1-dm20 complex (Supplementary Figure 11). Titration of this construct resulted in a clear binding curve with a *K*_*D*_ of 103 nM (Figure 4C) confirming that L2 only binds dm20 if the L1 binding site is occupied.

In the previous experiments we observed the presence of L1 promotes binding of L2 to site 2. Because sites 1 and 2 are coupled, we expect the occupation of site 2 by L2 also to influence the L1 binding site. To further explore the coupling we performed multiple FP assays titrating dm20 into labeled L1 in the presence of increasing amounts of L2. As measured before, the *K*_*D*_ of the L1-dm20 interaction was 1.8 µM in absence of L2. But as the amount of L2 increased so did the observed affinity of dm20 for L1 (Figure 4D). At saturating concentrations of L2, the observed *K*_*D*_ of the L1-dm20 interaction was roughly 8-fold tighter measuring 0.24 µM. This *K*_*D*_ is close to the 0.11 µM affinity measured between the parent design C104 and L1 suggesting that L2 restores the affinity towards C104 levels. This is consistent with the notion that the L1 interface residues are identical in dm20 and C104 and that L2 modulates structural fluctuations in the allosterically primed dm20 scaffold to reach the optimal L1 binding interface.

To understand the mechanism by which L2 improves apparent affinity of dm20 for L1, we examined the L1-dm20 binding kinetics on BLI in the presence and absence of L2 (Figure 4E). We immobilized L1 onto the biosensor and recorded the association and dissociation of dm20. We next repeated the experiment in the presence of saturating amounts of L2 and observed a ∼4x slower off rate compared to dm20 alone (Supplementary Table 5). This indicates that L2 stabilizes the L1-dm20 complex by slowing the dissociation of L1 from dm20.

## Discussion

We report the design of an allosterically regulated protein–protein interaction system built from three *de novo* designed components. The ACM, dm20, harbors two non-overlapping ligand-binding sites whose occupancies are coupled. To confer allosteric regulation potential to the binder, we allosterically primed the binder using mutagenesis: subtle mutations outside the L1 binding pocket change the binders’ conformational landscape creating an opportunity for a second designed ligand to regulate L1 binding affinity.

This work shows that explicit design against multiple states is not the only route to allosteric regulation: design against one conformation is sufficient when the competing states are generated implicitly, by mutations that redistribute the conformational landscape.

Because allosteric priming is mediated through substitutions, the number and position of the mutations may provide a dial for tuning coupling strength. Together with existing approaches, this framework could be valuable in building allosteric systems from the ground up to study the basic mechanisms by systematically varying parameters affecting allosteric coupling in ways not possible using natural allosteric proteins. These findings could also support the design of regulatory circuits for synthetic biology, or of therapeutics with improved on-target behavior.

Beyond demonstrating the approach, we also characterize the mechanism of the allosteric effect. L1 binding is required for L2 to engage dm20, and once bound, L2 decreases the off-rate of the L1–dm20 interface. Fully establishing the mechanism, and in particular the role of dynamics in the dm20 scaffold, will require structural and NMR analysis.

One open question is how the strength of coupling can be designed rationally. Saturating amounts of L2 increase the affinity of dm20 for L1 by roughly 8-10 fold which is comparable to the ∼20-fold contribution of the non-contacting α3 helix in PDZ3^5^, though weaker than the coupling achieved in other systems^26,27^. The conditional binding of L2 is more pronounced than its effect on L1 affinity: in the absence of L1 we detect no binding of L2 up to 100 µM, whereas in its presence the affinity is 100–200 nM. The origin of this asymmetry is unknown, and structural studies may reveal the underlying mechanism and inform design rules for controlling coupling strength. Another open question is whether the approach is restricted to particular scaffold-types or topologies. It has been suggested that the predisposition for allosteric regulation resides in the ensemble nature of proteins themselves^9^; if targeted mutation is sufficient to exploit it in designed proteins, the approach may prove widely useful.

## Methods

### Protein design

#### Mutant selection

To introduce subtle structural perturbations to C104 we selected residues that make interactions which promote “packing” of the C104 scaffold but do not directly bind L1. Single and double mutants were generated by mutating each of these to alanine and/or glycine. The mutations were introduced using PyRosetta^28^. The mutants were predicted with all 5 models of AlphaFold 2.0 and filtered on pLDDT ≥ 75 to ensure the mutations do not disrupt the folding of the protein. Selected designs were picked such that the mutations span all areas of the C104 scaffold. 24 designs were selected for experimental validation.

#### Backbone generation

Two approaches were taken to generate binders to mutant dm20. First we used RFdiffusion^20^ with dm20 bound to L1 as target using default settings of RFdiffusion (cite). Two hundred thousand backbones were generated of length 55-65 amino acids using residues 20, 28, and 59 on dm20 as hotspots. Backbones were filtered based on secondary structure, to select for helical bundles, and total sasa ≤ 3750 to enrich for globular, well-packing secondary structure elements. As a second approach we used the non-gradient descent AF2 hallucination framework^21,22^. We set up 1169 trajectories of 1500 steps with a mutation rate of 6-1. We initialized L1 fused to dm20 with a GlyGly linker in a single chain as the fixed target sequence followed by a 20-residue fixed polyglycine sequence and a 64 amino acid polyalanine sequence that was subjected to mutation/scoring during the trajectories. We wrote 3 custom “losses” to promote well-packed structures and plausible interfaces; a secondary structure element loss to promote stable 3-helix helical bundles, a distance loss (“res_com_dist”, residue 20 on dm20 to the center of mass of the helical bundle) to promote binding to the target surface on dm20, and a pAE_interaction loss to promote plausible interfaces. We also used the built-in “plddt” loss to attain pLDDT ≥ 85 for the ternary complex. The loss weights used here were 2,2,2,1 (pAE interaction loss at 1). Output backbones were filtered on pLDDT ≥ 75 for the ternary complex, res_com_dist loss ≤ 0.1, and pAE_interaction < 10.

#### Sequence design, refolding, and design selection

Sequence design was done with ProteinMPNN using default settings^25^. For the backbones generated with AF2 hallucination, the linker connecting L1 to dm20 and the ligand 2 designs to dm20 were removed prior to sequence design. For each backbone we generated 3 sequences while fixing the residue identities of dm20 and L1. The structure of each MPNN model was subsequently predicted using all 5 models of AlphaFold 2.0^24^. Filtering was done based on pLDDT ≥ 85 for the newly designed chain, pLDDT ≥ 80 for the full ternary complex, and pAE_interaction < 10. Selected designs underwent partial diffusion with “diffuser.partial_T” input values of 5, 10, and 15 to generate more backbone diversity followed by the same sequence design, refolding, and selection criteria as mentioned above. The designs that passed filtering were inspected for their interfaces, packing, and exposed hydrophobics. 15 designs were selected for experimental validation.

### Protein expression and purification

DNA fragments encoding the designs were ordered as eBlocks from Integrated DNA Technologies with compatible BsaI overhangs for golden gate cloning into the LM670 vector (Addgene Plasmid #191552). The L1 peptide was ordered as a clonal gene from Genscript in the vector pET-29b(+). Ligand2.4_F9K_F13K and scdm20 were ordered as clonal genes from Integrated DNA Technologies in the vector pET-IDT C His. Protein expression was done by transforming BL21(DE3) *E. coli* cells with plasmid DNA and inoculating 50 ml TBII autoinduction medium (Mpbio) supplemented with 50×5052, 20 mM MgSO_4_, trace metal mix, and 50 µg/ml kanamycin. Cultures were incubated overnight at 37 °C and harvested by centrifugation. The pellets were resuspended in lysis buffer (100 mM Tris, 200 mM NaCl and 50 mM imidazole; pH 8) supplemented with cOmplete™ Protease Inhibitor Cocktail (Roche) and DNAse (Sigma-Aldrich). The cells were lysed by sonication on ice-water. Soluble fractions were clarified by centrifugation at 16,639×g for 30 min. The proteins were purified by immobilized metal affinity chromatography (IMAC) using Ni-NTA resin (Qiagen). Washes were done using lysis buffer and the proteins were eluted with elution buffer (20 mM Tris, 100 mM NaCl and 500 mM imidazole; pH 8). As final purification step, the IMAC eluates were applied to a Superdex S75 Increase 10/300 GL size exclusion chromatography column using SEC running buffer (20 mM Tris and 100 mM NaCl; pH 8). Peak fractions corresponding to designs were pooled and concentrated using spin filters (Amicon; Millipore Sigma) and snap-frozen in liquid nitrogen and stored at -70 °C.

### Protein labeling and biotinylation

To biotinylate proteins for Biolayer Interferometry experiments, the protein was first expressed and purified with a C-terminal AviTag (GSLNDIFEAQKIEWHE). The L1 peptide was purified with a N-terminal AviTag and ubiquitin. Biotinylation was performed with Bulk BirA (Avidity) biotinylation kit according to the manufacturers protocol followed by purification with SEC.

To label L2 for Fluorescence Polarization experiments, a L2 construct where residue E39 is mutated to cysteine was ordered as a clonal gene from Integrated DNA Technologies (pET-IDT C His vector) and purified by IMAC and SEC as described earlier but with supplementation of 1 mM TCEP throughout the process. Following purification, a 500 µl labeling reaction was set up with 200 µM of design, 1 mM Alexa Fluor™ 488 C5 Maleimide (ThermoFisher Scientific), 1 mM TCEP, and 100 mM phosphate buffer pH 7.2 (50 mM Na_2_HPO_4_, 50 mM NaH_2_PO_4_). The reaction was incubated for 1.5 h at room temperature on a rotating platform, and subsequently quenched with 100 µl of 1 M DTT and purified with SEC. The AlexaFluor concentration was measured with a NanoDrop spectrophotometer. The A_280_ value was corrected for bleed-through from AlexaFluor’s absorbance with the correction factor 0.11, and was used to determine the protein concentration and the degree of labeling.

### Biolayer interferometry

BLI experiments were conducted on an Octet R8 BLI system (Sartorius) in HBS-EP+ buffer (10 mM HEPES pH 7.4, 150 mM NaCl, 3 mM EDTA, 0.05% surfactant P20; Cytiva) supplemented with 1 mg/ml Bovine Serum Albumin (BSA, Sigma-Aldrich).

Streptavidin-coated biosensors were equilibrated first for at least 10 min in HBS-EP+ buffer before performing measurements. Experiments were performed at 25 °C with orbital stirring at 1,000 rpm. The biosensors were loaded by dipping into 100−500 nM biotinylated protein until the response reached 10-50% of the maximum value followed by 60 s in fresh HBS-EP+ buffer to establish a baseline. For the mutant screening assays, the biosensors were loaded with biotinylated L1 and association was done with 1 µM of the designs for 300 s and dissociation in HBS-EP+ buffer for 600 s. For C104 and dm20 titrations against L1, the biosensors were loaded with biotinylated L1 and association was done with a dilution series of C104 or dm20 for 300 s followed by dissociation into HBS-EP+ buffer for 600 s. To determine the effect of the L1 on the binding of L2 to dm20, the biosensors were loaded with biotinylated dm20. Association was done with 5 µM L2 + 23 µM L1 or 5 µM L2 only until equilibrium followed by dissociation into HBS-EP+ buffer until the response reached baseline. To determine the effect of L2 on the dissociation rate of dm20-L1 complex, the biosensors were loaded with biotinylated L1 and two conditions were tested on the plate: a biosensor was associated with 20 µM dm20 + 25 µM L2 and dissociated into 25 µM L2, and another was associated with 20 µM dm20 and dissociated into HBS-EP+ buffer. In these assays, association was done for 300 s while dissociation was allowed to proceed until the response reached baseline. Kinetic fits were performed on buffer-subtracted data using the manufacturer’s software (Analysis Studio 13.0.1.35) assuming a 1:1 binding model. Data acquisition was performed using BLI Discovery data acquisition software 13.0.1.19.

### Fluorescence Polarization assays

FP experiments were performed in a 384-black non-binding plate (Corning) with 30 ul reaction volume. The assays were done with chemically synthesized L1 with C-terminal FITC (AltaBioscience) or AlexaFluor488-labeled L2, labeled as described earlier. To screen the ligand 2 designs against dm20, the designs were tested at 5 µM against 1 µM dm20 and 10 nM L1-FITC. 1 µM dm20 and C104 only were included in the assay. For C104 and dm20 titrations against L1, the proteins were titrated starting from 8 µM and 64 µM, respectively, with 15-point, 2x dilutions against 10 nM L1-FITC. For dm20 and scdm20 titrations against L2, the proteins were titrated starting from 100 µM and 8 µM, respectively, with 15-point, 2x dilutions against 10 nM L2-AlexaFluor488. For dm20 titrations against L1 in the presence of different regulator concentrations, dm20 was titrated from 32 µM with 15-point, 2x dilutions against 10 nM L1-FITC. This setup was repeated over a whole plate, with a different L2 concentration in each instance. L2 was tested at 4x dilutions from 100 – 0.024 µM. A titration with no L2 was included in the assay. Fluorescence polarization was measured with a CLARIOstarplus (BMG Labtech) at 25 °C with 200 flashes of 482-16 laser, calibrated with the tracer-only condition set as 10% of the gain value and 35 mP. Plates were let to equilibrate for 15 min before measurement. All experiments were done in triplicate. Curve fitting and binding affinity calculations were done with a one-site binding model (Y=Bmax∗X/(Kd+X) + Background).

### SEC-MALS

Size exclusion chromatography coupled to multi-angle light scattering (SEC-MALS) measurements were performed on an Arc premier HPLC system (Waters) connected to an in-line DAWN MALS detector and an Optilab refractive index detector (Wyatt Technology). Proteins were separated on a Superdex 75 Increase 10/300 GL column (Cytiva) at room temperature, equilibrated in phosphate-buffered saline at a flow rate of 0.4 mL/min. Per run, 50µL of protein at 2-5 mg/mL was injected. Light scattering detectors were normalized using BSA. Data were analyzed using ASTRA 8.3.1.21 software (Wyatt Technology).

## Author contributions

S.K. designed proteins, performed experiments and analysed data. L.D.B. performed experiments and analysed data. M.U. analysed data. D.D.S. supervised research. All authors wrote the manuscript.

## Acknowledgements

We thank Bart Hullegie and Anna Hullegie for generously supporting the research. We thank Alexander Fish for useful discussions on binding kinetics. We thank the Hubrecht Institute media preparation and IT facilities for supporting research, John Overvoorde and Tjeerd Faase for setting up lab infrastructure, Lukas Miles and Basile Wicky for providing golden gate vectors LM670 and LM671. This work was supported through Oncode base funding.

## Notes

### Competing Interest Statement

The authors have declared no competing interest.

## References

1. Changeux, J.-P. & Edelstein, S. J. Allosteric Mechanisms of Signal Transduction. Science 308, 1424–1428 (2005).

2. Fenton, A. W. Allostery: an illustrated definition for the ‘second secret of life’. Trends Biochem. Sci. 33, 420–425 (2008).

3. Monod, J., Wyman, J. & Changeux, J. P. ON THE NATURE OF ALLOSTERIC TRANSITIONS: A PLAUSIBLE MODEL. J. Mol. Biol. 12, 88–118 (1965).

4. Perutz, M. F. Stereochemistry of cooperative effects in haemoglobin. Nature 228, 726–739 (1970).

5. Petit, C. M., Zhang, J., Sapienza, P. J., Fuentes, E. J. & Lee, A. L. Hidden dynamic allostery in a PDZ domain. Proc. Natl. Acad. Sci. 106, 18249–18254 (2009).

6. Popovych, N., Sun, S., Ebright, R. H. & Kalodimos, C. G. Dynamically driven protein allostery. Nat. Struct. Mol. Biol. 13, 831–838 (2006).

7. Motlagh, H. N., Wrabl, J. O., Li, J. & Hilser, V. J. The ensemble nature of allostery. Nature 508, 331–339 (2014).

8. Hilser, V. J., Wrabl, J. O. & Motlagh, H. N. Structural and energetic basis of allostery. Annu. Rev. Biophys. 41, 585–609 (2012).

9. Gunasekaran, K., Ma, B. & Nussinov, R. Is allostery an intrinsic property of all dynamic proteins? Proteins 57, 433–443 (2004).

10. Tzeng, S.-R. & Kalodimos, C. G. Protein activity regulation by conformational entropy. Nature 488, 236–240 (2012).

11. Pacesa, M. et al. One-shot design of functional protein binders with BindCraft. Nature 646, 483–492 (2025).

12. Stark, H. et al. BoltzGen: Toward Universal Binder Design. 2025.11.20.689494 Preprint at 10.1101/2025.11.20.689494 (2025).

13. Corley, N. et al. Biomolecular design through latent reasoning with RFD4-Proteina. 2026.11.12.766037 Preprint at 10.64898/2026.11.12.766037 (2026).

14. Praetorius, F. et al. Design of stimulus-responsive two-state hinge proteins. Science 381, 754–760 (2023).

15. Pillai, A. et al. De novo design of allosterically switchable protein assemblies. Nature 632, 911–920 (2024).

16. Choi, J. H., Laurent, A. H., Hilser, V. J. & Ostermeier, M. Design of protein switches based on an ensemble model of allostery. Nat. Commun. 6, 6968 (2015).

17. Guo, Z. et al. Artificial allosteric protein switches with machine-learning-designed receptors. Nat. Biotechnol. 1–11 (2026) doi:10.1038/s41587-026-03081-9.

18. Shida, A. et al. De novo design of allosterically controlled enzymes. 2026.09.08.750245 Preprint at 10.64898/2026.09.08.750245 (2026).

19. Sahtoe, D. D. et al. Design of amyloidogenic peptide traps. Nat. Chem. Biol. 20, 981–990 (2024).

20. Watson, J. L. et al. De novo design of protein structure and function with RFdiffusion. Nat. 2023 6207976 620, 1089–1100 (2023).

21. Wicky, B. I. M. et al. Hallucinating symmetric protein assemblies. Science 378, 56–61 (2022).

22. An, L. et al. Hallucination of closed repeat proteins containing central pockets. Nat. Struct. Mol. Biol. 30, 1755–1760 (2023).

23. Jendrusch, M. A. et al. AlphaDesign: a de novo protein design framework based on AlphaFold. Mol. Syst. Biol. 21, 1166 (2025).

24. Jumper, J. et al. Highly accurate protein structure prediction with AlphaFold. Nat. 2021 5967873 596, 583–589 (2021).

25. Dauparas, J. et al. Robust deep learning–based protein sequence design using ProteinMPNN. Science 378, 49–56 (2022).

26. Reevaluation of the accepted allosteric mechanism of phosphofructokinase from Bacillus stearothermophilus | PNAS. https://www.pnas.org/doi/10.1073/pnas.050588097.

27. Barkley, M. D., Riggs, A. D., Jobe, A. & Burgeois, S. Interaction of effecting ligands with lac repressor and repressor-operator complex. Biochemistry 14, 1700–1712 (1975).

28. Chaudhury, S., Lyskov, S. & Gray, J. J. PyRosetta: a script-based interface for implementing molecular modeling algorithms using Rosetta. Bioinformatics 26, 689 (2010).

