## supplemental_data for "Design of site coupling in a synthetic multi-protein complex through allosteric priming"

### Supplementary Information

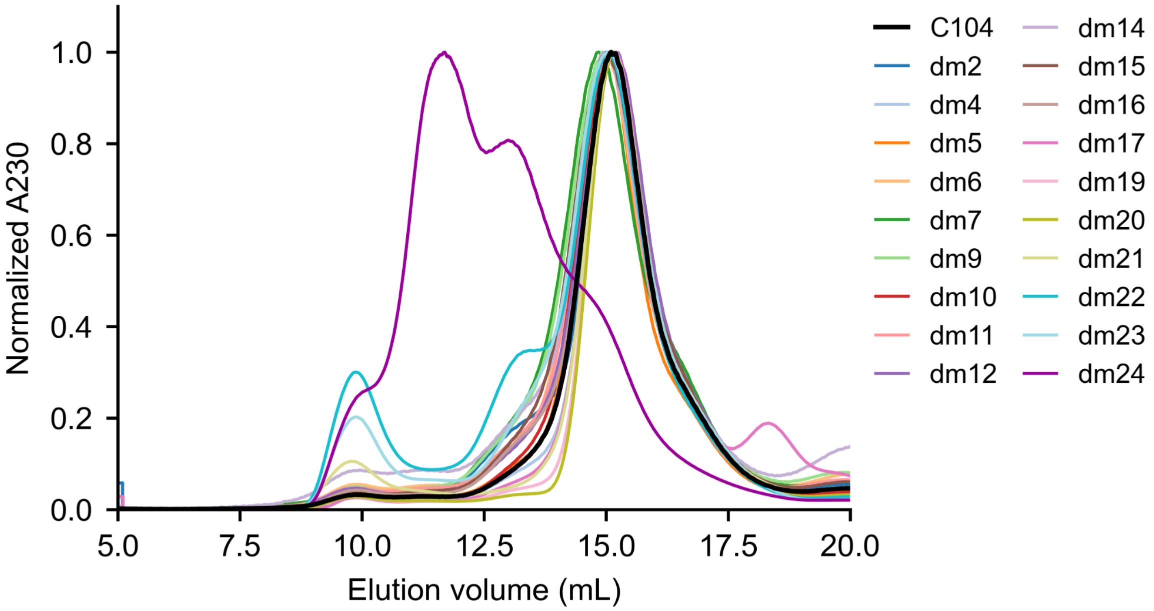


**Supplementary Figure 1. SEC traces of C104 and its mutants.** Overlay of normalized A230 signals of C104 and mutants on a Superdex 75 increase 10/300 GL.

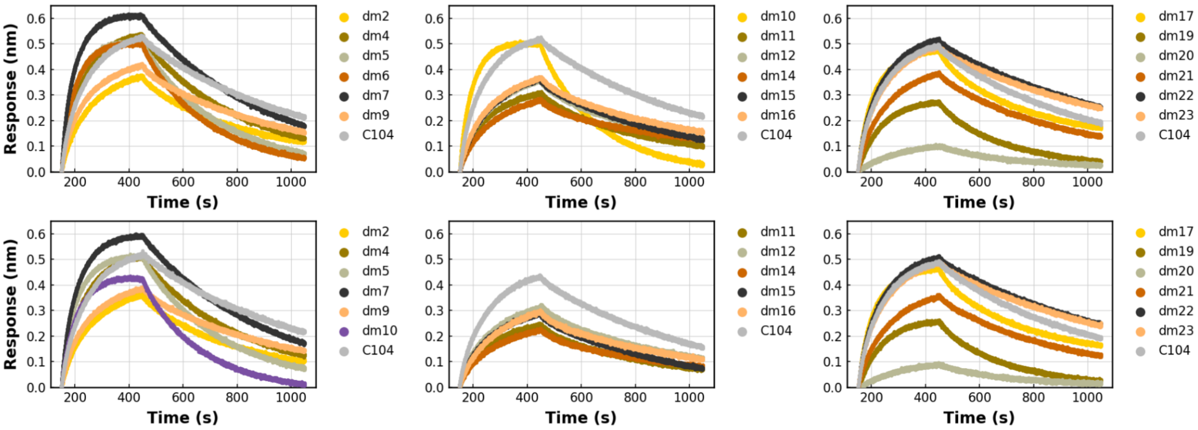


**Supplementary Figure 2. BLI L1 binding of C104 and mutants.** Kinetic traces of binding assays between immobilized L1 and 1 μM of binders. Each row is a biological replicate.

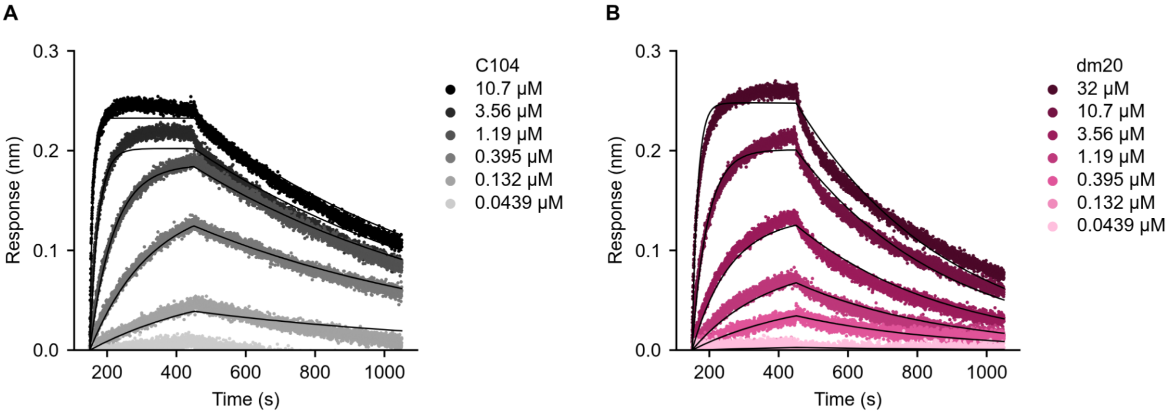


**Supplementary Figure 3. BLI binding assays. A)** Titration of C104 against immobilized L1. **B)** Titration of dm20 against immobilized L1.

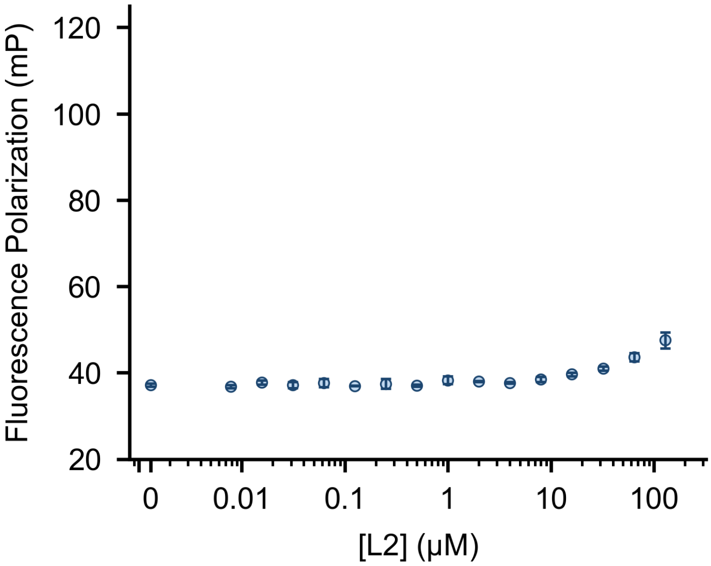


**Supplementary Figure 4. FP assay of L1-L2 interaction.** Titration of unlabeled L2 against FITC label L1. Mean ± SD of 3 technical replicates.

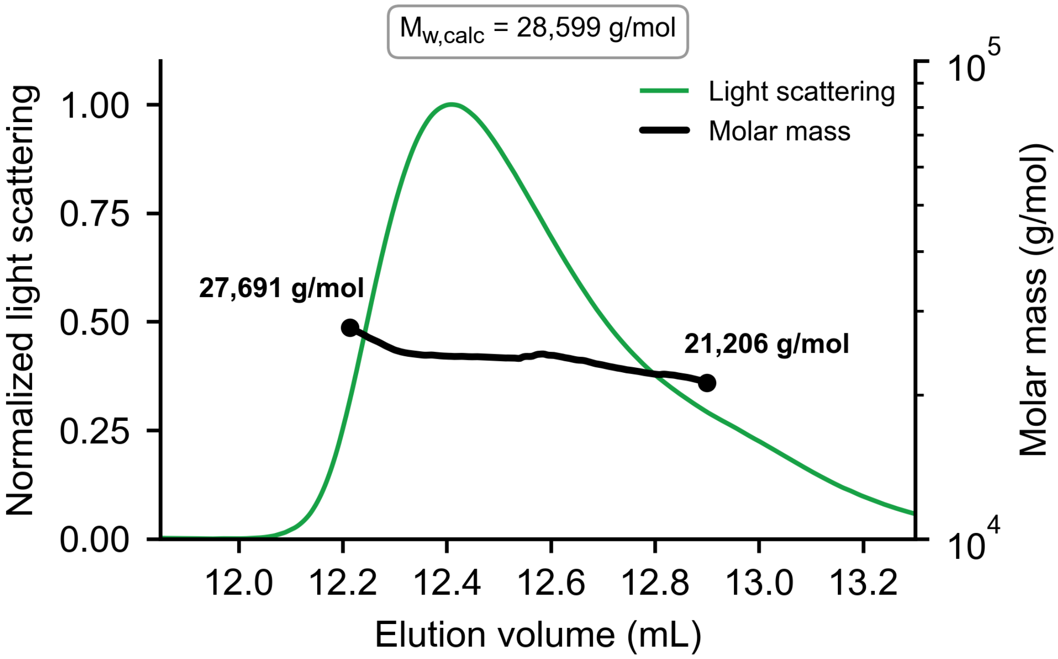


**Supplementary Figure 5. SEC-MALS ternary complex.** SEC-MALS analysis of the L1-dm20-L2 complex on a Superdex 75 increase 10/300.

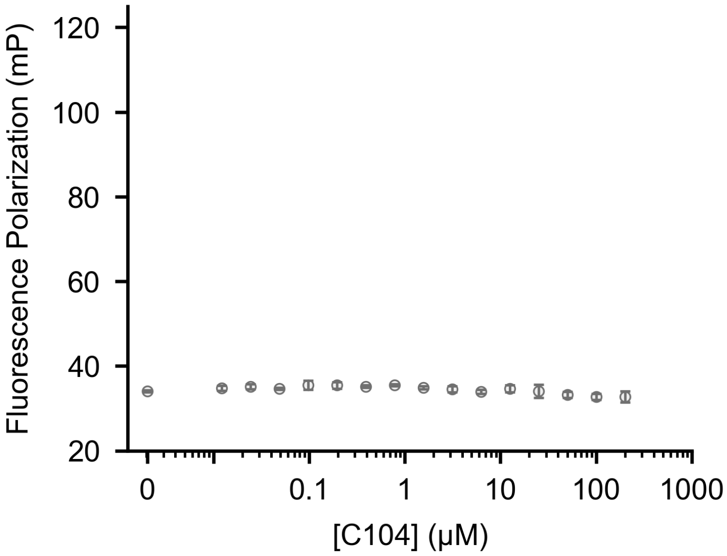


**Supplementary Figure 6. FP assay C104-L2 binding.** Titration of C104 against AlexaFluor488-labeled L2. Mean ± SD of 3 technical replicates.

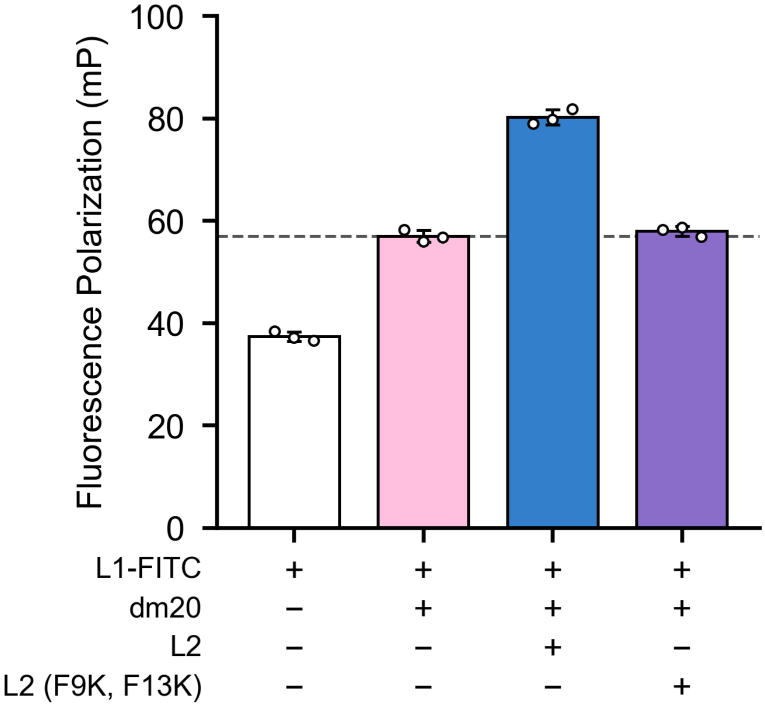


**Supplementary Figure 7. FP binding controls L2 interface mutant (F9K, F13K)**. Bars show the mean ± SD of 3 technical replicates. The dashed line represents baseline L1-dm20 polarization.

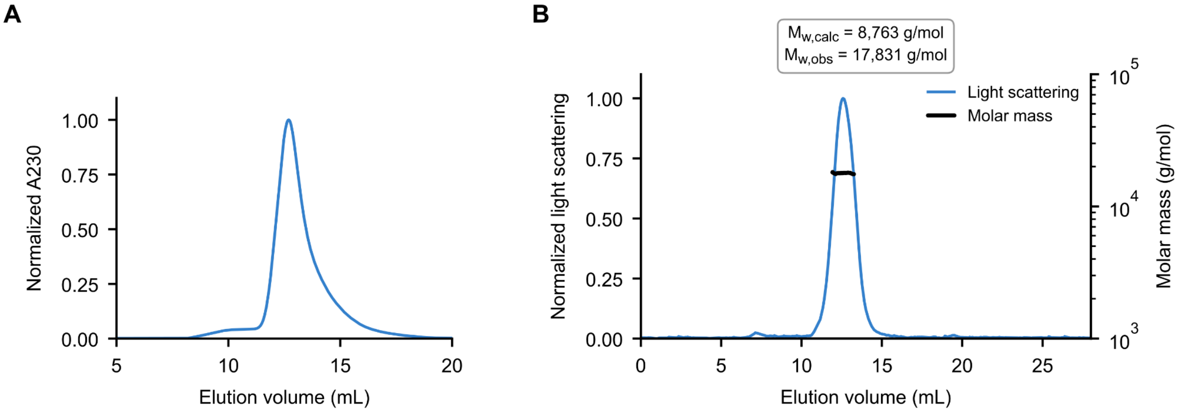


**Supplementary Figure 8. Oligomeric state of L2. A)** SEC trace showing normalized A230 signal. **B)** SEC-MALS trace. The light scattering signal was normalized on the highest value in the trace.

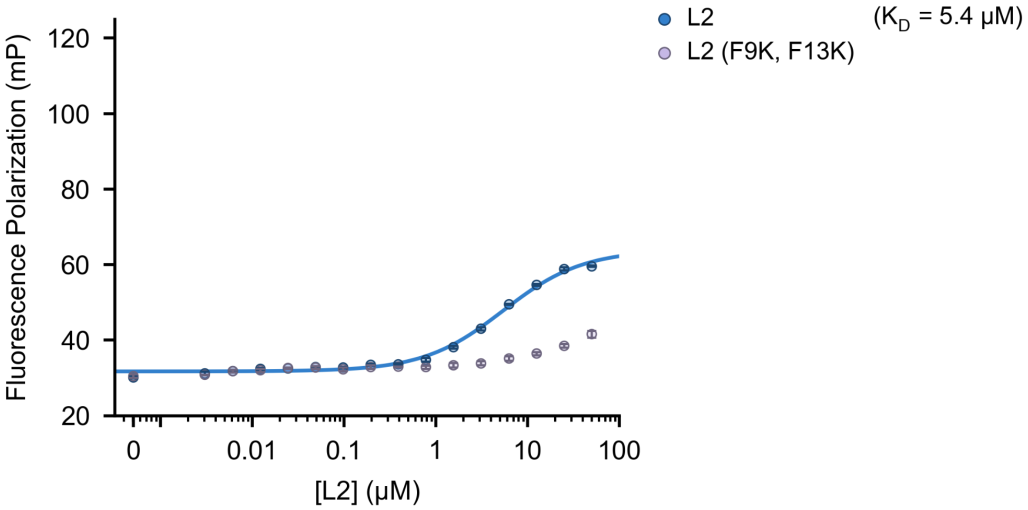


**Supplementary Figure 9. FP assay L2 self-association.** Titrations of L2 and its interface mutant against L2-AlexaFluor488 on FP. Mean ± SD of 3 technical replicates.

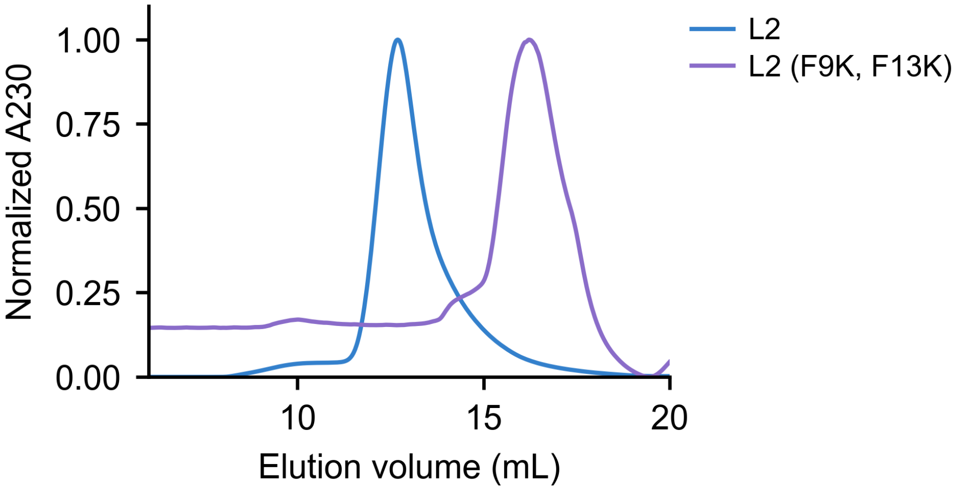


**Supplementary Figure 10. Oligomeric state L2 and its interface mutant.** Normalized Superdex 75 increase 10/300 SEC traces (absorbance 230 nm) of L2 and L2_F9K/F13K.

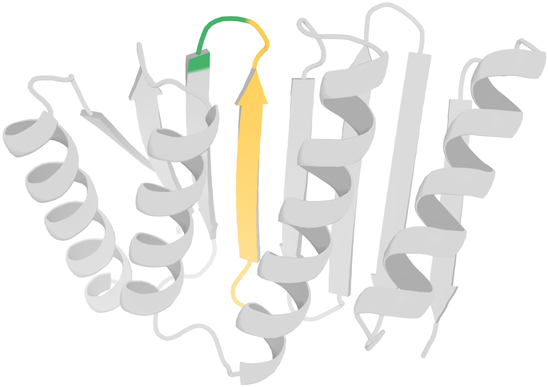

**Supplementary Figure 11. Structural model of the scdm20 construct.** A GlyGly linker (green) connects L1 (yellow) to dm20 (grey) yielding a single chain design with constitutively occupied binding cleft.

**Supplementary Table 1. List of C104 mutants**

| Mutant | Mutations |
| --- | --- |
| dm2 | E51A, Q78G |
| dm4 | E51A |
| dm5 | H62A, K82G |
| dm6 | H62A, K82A |
| dm7 | R71A, K75G |
| dm9 | R71A, Q78A |
| dm10 | V74A, K82G |
| dm11 | K75A, Q78A |
| dm12 | E51G, Q78A |
| dm14 | H62G, Q78A |
| dm15 | K75G, Q78G |
| dm16 | Q78G |
| dm17 | Y20A |
| dm19 | Y20A, V21A |
| dm20 | V21A, V24G |
| dm21 | F84A |
| dm22 | Y87A, V129A |
| dm23 | L83A, V129A |
| dm24 | V129A, L136A |

**Supplementary Table 2. FP fitting parameters**

| Design | $K_D$ (µM) | $R^2$ |
|---|---|---|
| **L1-FITC** | | |
| C104 | 0.111 ± 0.0024 | 0.9990 |
| dm20 | 2.9 ± 0.063 | 0.9991 |
| dm20 (FP panel; no L2) | 1.78 ± 0.045 | 0.9987 |
| dm20 (FP panel; 0.0244 µM L2) | 1.72 ± 0.034 | 0.9993 |
| dm20 (FP panel; 0.0977 µM L2) | 1.45 ± 0.026 | 0.9993 |
| dm20 (FP panel; 0.391 µM L2) | 1.01 ± 0.016 | 0.9995 |
| dm20 (FP panel; 1.56 µM L2) | 0.61 ± 0.015 | 0.9989 |
| dm20 (FP panel; 6.25 µM L2) | 0.412 ± 0.014 | 0.9978 |
| dm20 (FP panel; 25 µM L2) | 0.303 ± 0.013 | 0.9965 |
| dm20 (FP panel; 100 µM L2) | 0.238 ± 0.015 | 0.9920 |
| **L2-AlexaFluor488** | | |
| L2 | 5.48 ± 0.25 | 0.9957 |
| scdm20 | 0.103 ± 0.0082 | 0.9876 |

**Supplementary Table 3. Biolayer interferometry global kinetic fitting parameters.**

| Design | $K_D$ (µM) | $k_{\text{on}}$ ($M^{-1}$ $s^{-1}$) | $k_{\text{off}}$ ($s^{-1}$) | $R^2$ |
|---|---|---|---|---|
| **C104** | $0.104 ± 6.115 \cdot 10^{-10}$ | 11270 ± 62.51 | $1.172 \cdot 10^{-3} ± 2.273 \cdot 10^{-6}$ | 0.9885 |
| **dm20** | 1.216 ± 0.0055 | 1897 ± 8.2 | $2.308 \cdot 10^{-3} ± 3.235 \cdot 10^{-6}$ | 0.9906 |

**Supplementary Table 4. Design pipelines for each ligand 2 design.**

| Ligands | Design pipeline |
|---|---|
| ligand 2.1–2.3 | RFdiffusion |
| ligand 2.4–2.14 | AF2hall |

**Supplementary Table 5. Biolayer interferometry dissociation fitting parameters.**

| Trace | $k_{\text{off}}$ ($s^{-1}$) | $R^2$ |
|---|---|---|
| dm20 + L2 | $(4.102 ± 0.0032) \times 10^{-4}$ | 0.9956 |
| dm20 | $(16.03 ± 0.019) \times 10^{-4}$ | 0.9836 |
